# Multi-omics integration reveals a hepatic *Fgf21*–glucose–lipid axis linking HMGCR inhibition to mitochondrial dysfunction and statin-related side effects

**DOI:** 10.64898/2026.12.03.771131

**Authors:** Kristina Grausa, Mohammad Hossein Banabazi, Anna Miteniece, Elza Sile, Daniel Rivas, Baiba Vilne, Liga Zvejniece, Edgars Liepinsh, Maija Dambrova, Helgi B. Schiöth, Nikolay Oskolkov

## Abstract

Statins inhibit 3-hydroxy-3-methylglutaryl coenzyme A (HMG-CoA) reductase (HMGCR) and have been reported to exert adverse effects on mitochondrial function, yet the underlying mechanisms remain unclear. To investigate this, we developed an analytical integrative multi-omics model based on transcriptomic, metabolomic, and phenotypic information from mice with *Hmgcr* knockout. The resulting integrative multi-omics network identifies glucose and the hepatokine fibroblast growth factor 21 (*Fgf21*) as central hubs, with acylcarnitines and ceramides as the key lipid metabolites within this network. The observed gene–glucose–lipid axis is consistent with hepatic stress signalling, particularly via upregulated *Fgf21*, likely representing an adaptive response to reduced glucose availability and impaired lipid utilization. Together, these findings suggest that *Hmgcr* knockout is accompanied by glucose insufficiency, mitochondrial lipid accumulation, and *Fgf21*-mediated stress signalling, which may explain the systemic metabolic consequences of disrupting cholesterol biosynthesis, analogous to statin treatment. This study additionally demonstrates the power of integrative multi-omics analysis to uncover coordinated molecular relationships across biological layers, revealing potential regulatory and metabolic connections, such as the novel linkage between *Fgf21*, acylcarnitines, and ceramides, that remain hidden when individual omics datasets are analyzed in isolation.

## Introduction

The enzyme HMGCR (3-hydroxy-3-methylglutaryl-CoA reductase) catalyzes the rate-limiting step of the mevalonate pathway, which produces cholesterol and multiple isoprenoid intermediates essential for cellular metabolism [1]. Pharmacological inhibition of HMGCR by statins is widely used to reduce circulating LDL cholesterol and prevent cardiovascular disease. Despite their clinical benefits, statins have been reported to be associated with adverse effects including liver damage and muscle weakness, suggesting that suppression of HMGCR activity affects fundamental metabolic processes beyond cholesterol synthesis [2]. Understanding the molecular mechanisms linking HMGCR inhibition to systemic metabolic dysfunction therefore remains an important challenge [3, 4].

Recent work using tamoxifen-induced *Hmgcr* knockout mice demonstrated that loss of HMGCR activity leads to acute liver failure characterized by severe disruption of mitochondrial fatty-acid β-oxidation and massive accumulation of long-chain acylcarnitines [5]. The study revealed that HMGCR activity is essential for maintaining hepatic energy homeostasis, highlighting a critical mechanistic link between cholesterol biosynthesis and mitochondrial lipid metabolism. The accumulation of long-chain acylcarnitines observed in *Hmgcr*-deficient mice further suggests that impaired fatty-acid oxidation may represent a key metabolic mechanism underlying statin-associated side effects.

While these findings established a central role of the *Hmgcr* gene in hepatic mitochondrial metabolism, the regulatory networks connecting hepatic gene expression changes with hepatic metabolite alterations and whole body systemic phenotypes remain incompletely understood. Biological systems operate through highly interconnected molecular layers, and perturbations in tissue-specific metabolic enzymes often propagate through coordinated transcriptional and metabolic cascade of responses in the whole body. Integrative multi-omics approaches have therefore emerged as powerful strategies for characterizing complex biological systems by simultaneously analyzing relationships between multiple layers of biological information [6, 7]. By integrating complementary molecular datasets, such approaches can uncover coordinated molecular modules and regulatory networks that would remain hidden when individual omics layers are analyzed independently [6].

Multi-omics integration is a rapidly developing research area defined by the concept of an anchor, which determines how datasets are linked [7]. Based on the choice of anchor, three main integration strategies are distinguished: 1) horizontal, where shared genomic features e.g. genes represent the anchors [8–10], 2) vertical, with shared statistical observations e.g. cells or samples as anchors [11–13], and 3) diagonal integration, where typically disease is common across the individuals but no explicit links between features or statistical observations are present [14–16]. The former two approaches require shared data attributes, which limits their statistical power given current technological constraints on producing large-scale datasets with shared attributes. In contrast, diagonal integration does not require shared attributes and is increasingly viewed as a promising strategy to overcome this limitation and enhance statistical power [7].

In recent years, multivariate machine learning vertical integration frameworks based on matrix factorization such as supervised Data Integration Analysis for Biomarker discovery using Latent cOmponents (DIABLO) [11] and unsupervised Multi-Omics Factor Analysis (MOFA) [12] have been successfully applied to metabolic research, where transcriptional regulation and metabolite flux are tightly interconnected and jointly determine cellular metabolic states [6, 17, 18]. These approaches enable the identification of correlated features across multiple omics layers, such as transcriptome-metabolome or metabolome-proteome networks, that represent coordinated molecular responses to physiological perturbations. Both frameworks rely on linear matrix factorization, which keeps model complexity and overfitting lower than in non-linear approaches, an advantage at the small sample sizes typical of multi-omics studies [6].

In the present study (Figure 1), we applied the unsupervised MOFA and supervised DIABLO integrative transcriptomic–metabolomic-phenotypic analysis to liver samples obtained from the *Hmgcr* knockout (KO) mouse model to identify coordinated transcript-metabolite signatures potentially associated with disruption of cholesterol biosynthesis. Unlike alternative studies focusing on individual molecular layers [5, 19], our integrative approach aims to uncover molecular networks that link phenotypic characteristics, i.e. plasma biochemistry profile, with transcriptional regulation and metabolic remodeling in the liver due to the *Hmgcr* gene knockout. Using DIABLO-based multi-omics integration, we identified a hepatic molecular network likely induced by *Hmgcr* knockout that links the stress-responsive gene *Fgf21* to glucose and lipid metabolites, including acylcarnitines and ceramides, which are key intermediates in mitochondrial fatty acid oxidation and sphingolipid metabolism.

**Figure 1.**
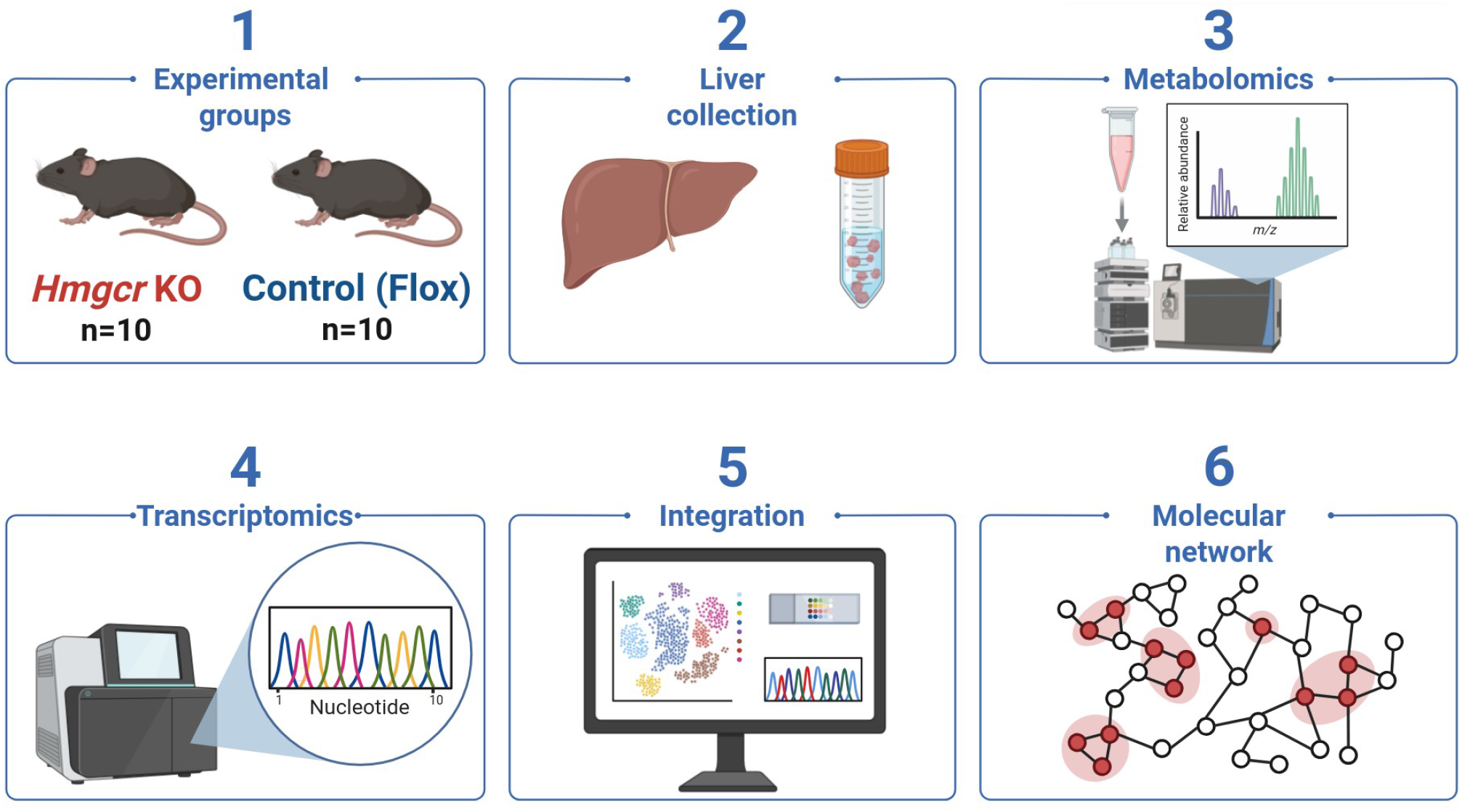
Study workflow depicting the experimental setup, data collection, and multi-omics integration in the *Hmgcr* knockout (KO) mouse model. The figure was built using BioRender.

Collectively, these findings underscore the value of multi-omics integration in uncovering previously hidden metabolic crosstalk [5], suggesting how mevalonate pathway perturbation potentially reprograms hepatic metabolism and offering a hypothetical mechanistic basis for the mitochondrial lipid stress and systemic side effects arising from statin-mediated HMGCR inhibition.

## Methods

### Experimental setup

The *Hmgcr* floxed (flox) mouse line was generated by CRISPR/Cas9-mediated genome engineering, and homozygous *Hmgcr*^LoxP/LoxP^ mice were crossed with *Rosa26*^Cre/WT^ mice to enable tamoxifen-inducible *Hmgcr* deletion. *Hmgcr* knockout was induced by dietary administration of tamoxifen-containing chow continuing for 5 days. Following induction, animals developed rapidly progressing hepatic dysfunction; blood samples were collected on days 5–7 for females and days 5, 7, 9, and 11 for males to monitor plasma alanine aminotransferase (ALT) as a marker of liver injury. Animals were euthanized at the humane endpoint when ALT exceeded 200 IU/L, corresponding to approximately Days 5–7 in females and Days 7–11 in males. The experimental design included *Hmgcr*-KO animals and tamoxifen-treated floxed (flox) control animals. Please see the Methods section in [5] for details. At the endpoint, liver tissue was collected for transcriptomic and metabolomic profiling, together with additional biochemical, mitochondrial, gene-expression, and histological measurements. For the present integrative analysis, we used the matched liver transcriptomic, metabolomic, and phenotypic data generated in this study, comprising n = 10 *Hmgcr*-KO (including 5 males and 5 females) and n = 10 floxed control (5 males and 5 females as well) animals (Figure 1).

### Biochemical and phenotypic measurements

Biochemical measurements were obtained from *Hmgcr*-KO and floxed control mice as described in the original study [5]. The phenotypic variables included in the multi-modal integration were total cholesterol, glucose, triglycerides (TG), plasma β-hydroxybutyrate (β-HB) and blood urea nitrogen (BUN). These measurements were used to characterize systemic glucose and lipid homeostasis, ketone-body metabolism, nitrogen metabolism, and hepatic injury. Biochemical parameters were measured using commercially available assay kits according to the manufacturers’ instructions, as detailed in the original publication [5]. The resulting measurements were integrated with liver transcriptomic and metabolomic profiles to investigate the relationships between molecular changes and physiological phenotypes following *Hmgcr* deletion.

### Transcriptomics and metabolomics data generation

For transcriptomic profiling, total RNA was isolated from liver tissue using the AllPrep DNA/RNA/miRNA Universal Kit (Qiagen, Hilden, Germany). Ribosomal RNA was depleted from 200 ng of total RNA using the MGIEasy rRNA Depletion Kit, followed by directional library preparation using the MGIEasy RNA Directional Library Prep Set (both MGI Tech, Shenzhen, China). Library quality and concentration were assessed using an Agilent 2100 Bioanalyzer (Agilent Technologies, Santa Clara, CA, USA) and a Qubit 2.0 fluorometer (Life Technologies, Carlsbad, CA, USA), respectively. Libraries were sequenced on the DNBSEQ-G400RS platform (MGI Tech, Shenzhen, China) using 150-bp paired-end reads, yielding a median of 26.8 million read pairs per sample (range 22.7–40.0 million).

Targeted metabolomics analysis of mouse liver tissue was performed using the Biocrates MxP® Quant 500 platform (Biocrates Life Sciences AG, Innsbruck, Austria), which quantifies up to 630 metabolites across 26 biochemical classes. Metabolite detection was achieved via flow-injection and liquid chromatography-tandem mass spectrometry (FIA-MS/MS and LC-MS/MS). The platform includes both flow-injection and liquid-chromatography tandem mass spectrometry measurements, providing quantitative coverage of small molecules and lipid species, including acylcarnitines, ceramides, and hexosylceramides. Samples were processed using standardized procedures with internal standards and analyzed under ISO 9001:2015-certified quality-management guidelines. The resulting metabolomics abundance matrix was generated after excluding metabolite measurements below the detection limit.

### Transcriptomics analysis

RNA-seq data were processed using the nf-core/rnaseq pipeline [20]. Initial quality control of raw reads was performed with FastQC [21], a comprehensive final report was generated by MultiQC [22], and adapter and quality trimming were carried out using Trim Galore [23]. Trimmed reads were then aligned to the mouse GRCm39 reference genome using STAR [24], a splice-aware aligner designed for RNA-seq data. Gene-level expression was quantified with Salmon [25] using Ensembl GRCm39.115 annotation (GTF), and transcript per million (TPM) normalized counts were generated for downstream integrative analysis.

Potential batch effects were assessed using Principal Component Analysis (PCA) and Multi-Dimensional Scaling (MDS) via *prcomp* and *cmdscale* functions in base R, respectively, as well as by examining anomalies in the MultiQC quality metrics, including percentage of ribosomal RNA, duplication rate, and percentage of uniquely aligned reads. The potential confounding effect of sex was additionally investigated by correlating the leading principal components with the sex variable using Spearman’s rank correlation via *cor.test* function with *method=”spearman”* parameter in base R. Overall, no strong confounding factors were identified, indicating that the vast majority of variation in the gene expression data could be attributed to *Hmgcr* knockout status. The RNAseq dataset was filtered to remove low-variance and low-expression genes with a mean TPM ≥ 1 in at least one, i.e. KO or flox, group.

Univariate feature pre-selection via differential gene expression analysis was implemented as a data pre-processing step prior to multi-omics integration in order to avoid the curse of dimensionality [26] due to the very limited sample size. Differential expression was assessed for each gene using a two-sided Mann-Whitney U (Wilcoxon rank-sum as implemented in *wilcox.test* function in base R) test comparing flox and *Hmgcr* knockout samples, and resulting p-values were corrected for multiple testing using the Benjamini-Hochberg false discovery rate (FDR) method via *p.adjust* function in R. Log10 fold-change was calculated from median TPM values in each group. Genes were considered significantly differentially expressed at FDR < 0.05 and | log10 fold-change | > 1.2.

### Metabolomics analysis

Liver metabolomics data were preprocessed by first removing metabolites with missing values in more than 80% of samples, after values below the limit of detection (LOD) had been coded as missing. Remaining missing values were imputed using half of the minimum observed value for each metabolite across all samples. Quantile normalization was applied to the metabolomics data to equalize the probability distributions of metabolite intensities across all samples, thereby removing systematic technical variation arising from run-to-run or instrument-related differences while preserving relative biological differences. This approach ensures that each sample follows the same empirical distribution, making metabolite intensities comparable across samples and enabling robust downstream multivariate analyses. Sample-level structure was assessed by multidimensional scaling (MDS) of the imputed and quantile-normalized metabolomics data via the *cmdscale* function in base R, with samples colored by sex and *Hmgcr* status (flox vs. knockout).

Similarly to the transcriptomics data, we pre-selected metabolites via univariate differential analysis in order to avoid the curse of dimensionality. Differential abundance between flox and knockout groups was evaluated for each metabolite using a two-sided Mann-Whitney U (Wilcoxon rank-sum via the *wilcox.test* function in base R) test, and resulting p-values were corrected for multiple testing using the Bonferroni method. Log10 fold-change for each metabolite was calculated from median abundance values in each, i.e. flox and knockout, group. Metabolites were considered significantly differentially abundant at Bonferroni-adjusted p < 0.05. Significantly altered metabolites were visualized using a hierarchically clustered heatmap of normalized abundance values, and individual metabolite levels were further examined via boxplots.

### Multi-omics and phenotypic data integration

Unsupervised multi-modal integration of liver transcriptomics, metabolomics, and phenotypic data was performed using Multi-Omics Factor Analysis, MOFA2 v.1.12.1. Prior to integration, phenotypic missing values (plasma beta-hydroxybutyrate, blood urea nitrogen, and triglycerides) were imputed with the group mean, and phenotypic variables were log10-transformed; samples were then matched across the three data layers by intersecting sample identifiers. The three matrices (two omics, i.e. expression and metabolomics, and phenotype table) were modeled jointly under Gaussian likelihoods, with the model trained to estimate up to 20 latent factors, automatically dropping factors explaining less than 5% of variance in all modality layers (maximum 1000 iterations, seed = 2018). Variance decomposition was performed to quantify the proportion of variance in each omics layer explained by each retained latent factor, and factor loadings were used to identify the top contributing features from each modality layer.

To visualize the joint latent structure at the sample level, MOFA factor scores were further reduced using uniform manifold approximation and projection (UMAP [27]; n_neighbors = 6, min_dist = 1) and t-distributed stochastic neighbor embedding (t-SNE [28]; perplexity = 6), producing a consensus embedding reflecting the combined transcriptomic, metabolomic, and phenotypic signal rather than any single data modality. Embeddings were visualized with sample points colored by *Hmgcr* status (flox vs. KO), and contribution to sample clustering from individual MOFA factors.

Further, supervised multi-omics integration of liver gene expression, metabolomics, and phenotypic data was performed by the Data Integration Analysis for Biomarker discovery using Latent cOmponents (DIABLO) framework informed by the *Hmgcr* knockout status via *mixOmics v.6.26* R package. Prior to integration, individual data layers were explored separately using principal component analysis (PCA) and Partial Least Squares Discriminant Analysis (PLS-DA), and univariate differential analyses (Spearman correlation and Mann-Whitney U tests with Benjamini-Hochberg FDR correction) were performed on gene expression and metabolomics data to characterize associations with *Hmgcr* knockout status.

For the integrative model, expression, metabolomics, and phenotypic matrices were combined as predictor blocks (X) with *Hmgcr* status (flox vs. knockout) as the outcome variable (Y), using a design matrix specifying an assumed strong pairwise correlation (design value of 1) between all modality blocks via *mixOmics v.6.26* R package. The optimal number of latent components was determined by evaluating classification error rates across *max.dist*, *mahalanobis.dist*, and *centroids.dist* metrics using M-fold cross-validation (2 folds, 5 repeats) via the *block.splsda* performance function, which identified two components as optimal. Sparse block PLS-DA (DIABLO) was then tuned using LASSO-based variable selection to determine the optimal number of features retained per component for each omics block, again assessed by M-fold cross-validation implemented in *mixOmics v.6.26* R package.

The final sparse DIABLO model was fitted using the tuned feature sets, and integration results were visualized using sample-level plots (individual and arrow plots), variable-level correlation circle plots, circos plots, and correlation networks (cutoff |r| ≥ 0.88) to characterize cross-omics feature relationships. A clustered image map (*cimDiablo*) was used to visualize the combined multi-omics signature distinguishing flox and knockout samples. Model classification performance was assessed by predicting *Hmgcr* status from the integrated omics data using the Mahalanobis distance and comparing predicted classes to true labels via majority vote. Model performance was assessed using held-out subsets from the cross-validation, providing metrics of classification accuracy and robustness of the multi-omics signature. All analyses were conducted via *mixOmics v.6.26* R package, following procedures adapted from the previously established supervised multi-omics integration workflows [6, 11].

## Results

The unsupervised integration of liver transcriptomic, metabolomic, and phenotypic data using MOFA revealed substantial coordinated variation across the two omics and phenotypic layers. Transcriptomic and metabolomic data showed the highest overall proportion of variance explained by the MOFA model (78% and 79%, respectively), whereas phenotypic variables showed a lower, although still substantial, proportion of explained variance (67%). MOFA identified four latent factors (LFs), with the first LF capturing coordinated variation across all three data modalities, indicating metabolomics, transcriptomics and phenotypic values to be strongly co-varying within the first MOFA latent factor. This LF explained 66% of the variation in the transcriptomic data, 73% in the metabolomic data, and 19% in the phenotypic data, indicating that transcriptomic and metabolomic variation is strongly coordinated and that phenotypic features also contribute to this major axis of multi-omics variation. Phenotypic variables contributed most prominently to the second LF, explaining 47% of its variation, whereas transcriptomic data made more modest contributions to the third (9%) and fourth (6%) LFs (Supplementary Figure 1).

To further characterize the molecular and phenotypic variation captured by the MOFA integration, we performed non-linear dimensionality reduction of the MOFA latent factor scores using UMAP [27] (Figure 2), and t-SNE [28] (Supplementary Figure 2). As these embeddings were derived from the integrated latent factor space rather than from individual data modalities, they provide a joint representation of variation across transcriptomic, metabolomic, and phenotypic measurements. Both dimensionality reduction approaches revealed a clear separation between the flox and *Hmgcr* KO groups, indicating that the integrated latent representation captures the molecular and phenotypic differences associated with *Hmgcr* deletion.

**Figure 2.**
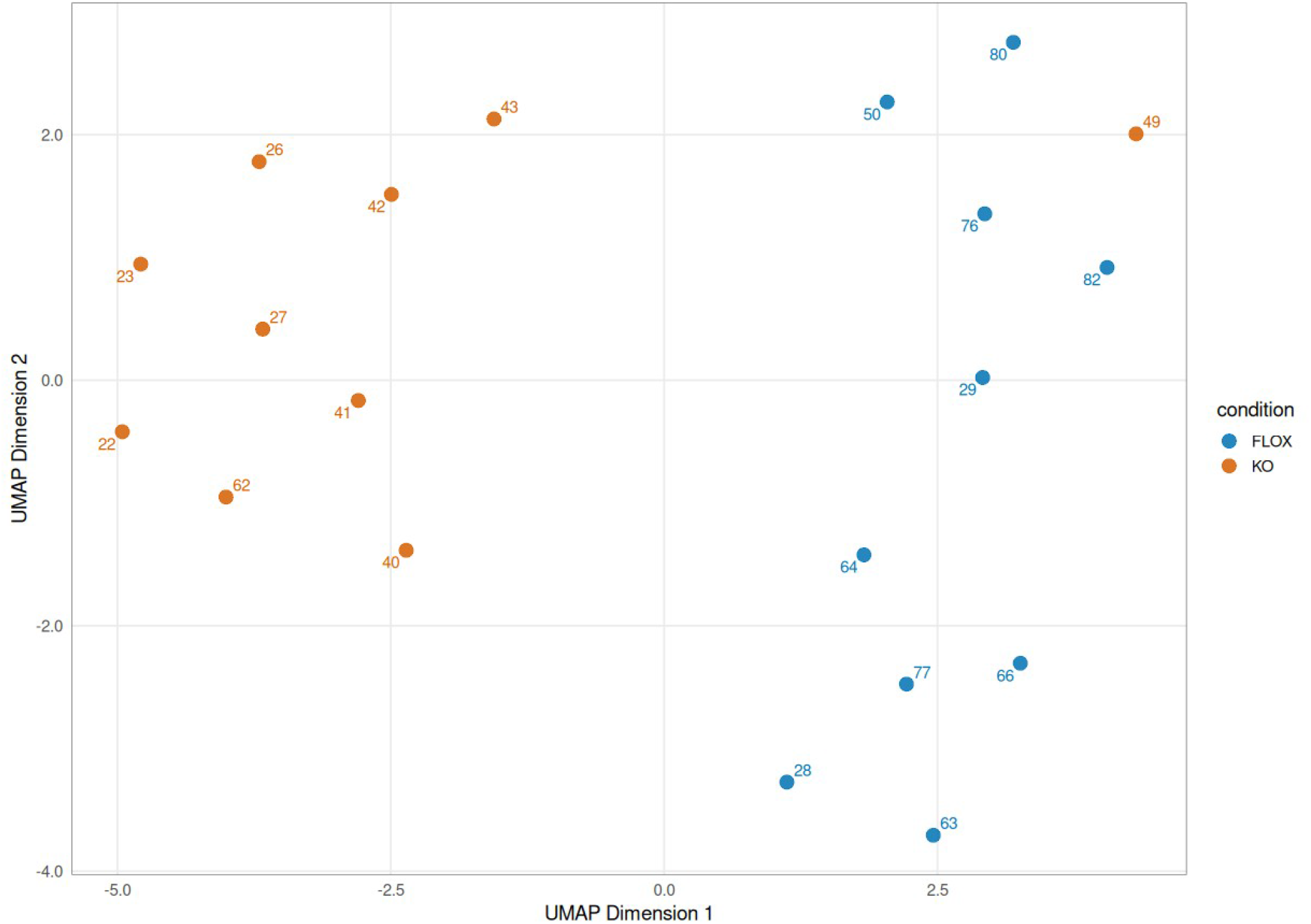
UMAP dimensionality reduction computed on MOFA Latent Factors (LFs) resulting from multi-modal integration of liver transcriptomics, metabolomics and phenotypic data of the *Hmgcr* knockout and control (flox) mice.

Notably, one KO sample (sample 49) consistently clustered with the flox group in both t-SNE and UMAP analyses, rather than with the remaining KO samples. The concordance of this observation across two independent dimensionality reduction approaches suggests that sample 49 represents a distinct molecular and phenotypic profile within the KO cohort. This pattern may indicate an incomplete or attenuated response to *Hmgcr* knockout in this individual, although the present analysis cannot establish the underlying cause.

Overall, the unsupervised integrative MOFA analysis revealed substantial covariance across the omics and phenotypic modalities, suggesting coordinated variation among liver transcriptomic, metabolomic, and phenotypic features. The genome-wide linkage across the data modalities established by MOFA motivates the next step of supervised data integration with a DIABLO method informed by the *Hmgcr* knockout to capture cross-modality relationships and identify a molecular interaction network associated with the knockout that may not be detected by analyses of individual molecular and phenotypic layers. The integrative supervised DIABLO model was fitted on the same three input matrices (transcriptomics, metabolomics, and phenotypic table) as MOFA. Model performance was evaluated on held-out cross-validation subsets, on which the DIABLO model reached 90% accuracy for flox vs. knockout classification suggesting good confidence of the interpretation of the DIABLO results presented below.

The integrative supervised DIABLO analysis identified a coordinated hepatic gene–metabolite-phenotype network associated with *Hmgcr* knockout in mice with edges representing feature-feature correlations above a stringent threshold with Pearson’s correlation coefficient |r| ≥ 0.88 (Figure 3). Network topology revealed that the hepatokine gene *Fgf21* and the glucose phenotype displayed the highest degree centrality among all nodes in the graph, establishing them as the principal hubs mediating cross-omics connectivity driven by the effect of *Hmgcr* knockout.

**Figure 3.**
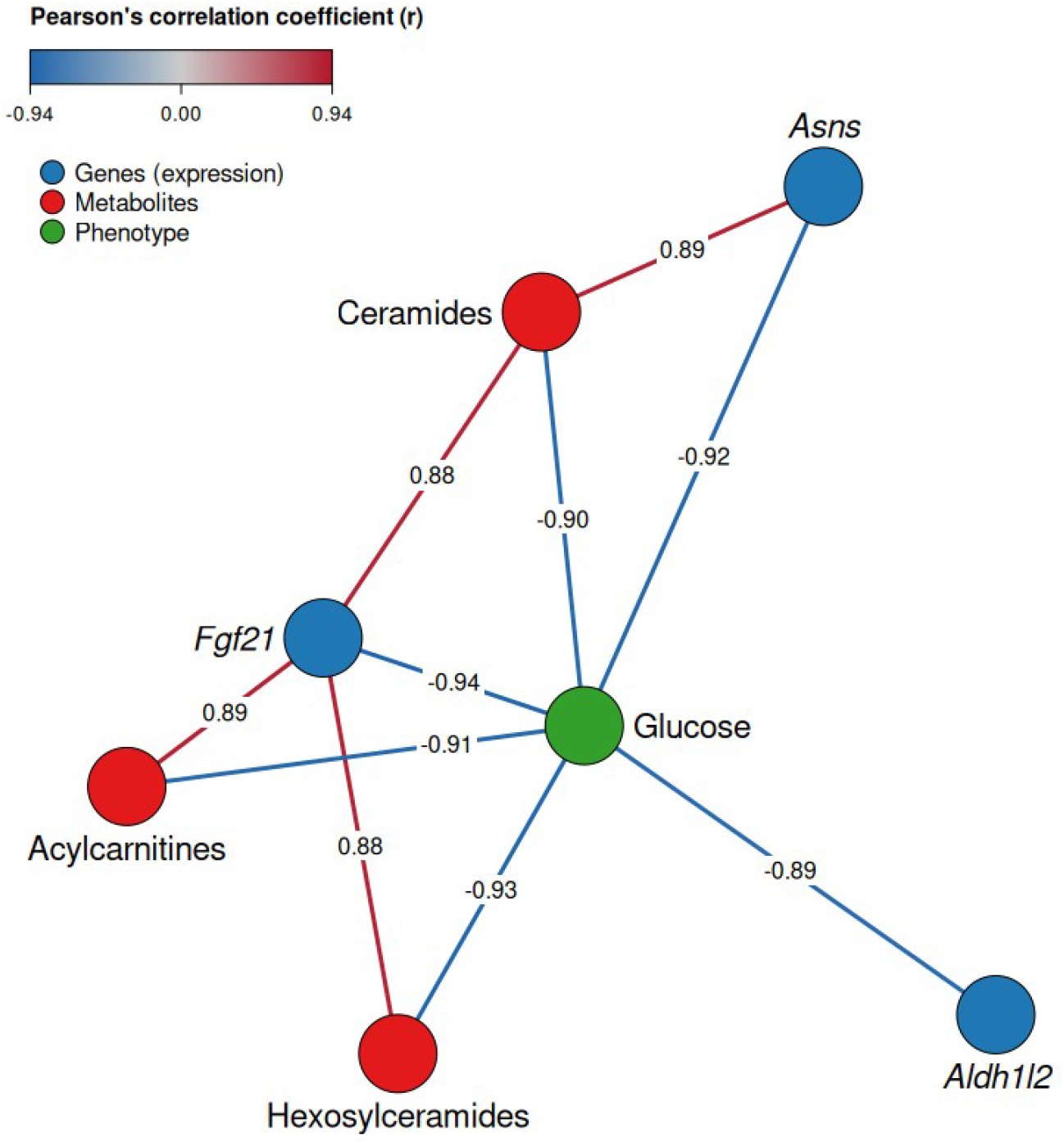
Liver gene-metabolite-phenotype network resulted from the DIABLO integrative multi-omics model highlights the key molecular associates such as glucose, hepatokine *Fgf21*, acylcarnitines (Octadecenoyl-carnitine C18:1), ceramides (Ceramide (d18:2/18:0) Cer(d18:2/18:0)), and hexosylceramides (Hexosylceramide (d18:2/24:0) HexCer(d18:2/24:0)) of the *Hmgcr* knockout in mouse liver. The weights on the network edges indicate the Pearson’s correlation coefficient (positive or negative) between the features in the network. Only strongest correlations with Pearson’s correlation coefficient |r| ≥ 0.88 are shown.

Glucose emerges as the network’s dominant hub, anchoring cross-omics connectivity by directly bridging transcriptional and metabolic nodes that would otherwise remain disconnected. The network includes the hepatokine *Fgf21* and the metabolic genes asparagine synthetase (glutamine-hydrolyzing), *Asns*, and aldehyde dehydrogenase 1 family member L2, *Aldh1l2*, together with acylcarnitines (Octadecenoyl-carnitine C18:1), ceramides (Ceramide (d18:2/18:0) Cer(d18:2/18:0)), and hexosylceramides (Hexosylceramide (d18:2/24:0) HexCer(d18:2/24:0)). The hepatokine *Fgf21* forms a second hub within the network, closely connected to glucose and to the acylcarnitine, ceramide and hexosylceramide species. *Asns* and *Aldh1l2* are also connected to the glucose-centered network, linking transcriptional responses to changes in both carbohydrate and lipid metabolism. The coordinated presence of glucose, *Fgf21*, acylcarnitines, ceramides, and hexosylceramides suggests that *Hmgcr* knockout might be associated with a broad disturbance of hepatic energy metabolism rather than an isolated alteration of cholesterol biosynthesis.

The molecular network in Figure 3 further reveals distinct patterns of positive and negative associations among the selected multi-omics features. Positive correlations are primarily observed between *Fgf21* and lipid metabolites, including acylcarnitines, ceramides, and hexosylceramides. In contrast, glucose shows predominantly negative associations with *Fgf21*, *Asns*, *Aldh1l2*, acylcarnitines, ceramides, and hexosylceramides. This pattern places glucose at the centre of an opposing relationship between glucose availability and the activation of hepatic stress signalling and lipid metabolic disturbances. Together, these associations link reduced glucose availability to increased hepatic *Fgf21* expression and to the accumulation of acylcarnitines, ceramides and hexosylceramides, which represent metabolite classes previously associated with impaired mitochondrial fatty-acid oxidation and hepatic metabolic stress [5, 33].

To visualize the combined multi-omics signature underlying *Hmgcr* knockout status, we generated a heatmap of the top DIABLO-selected features from the liver transcriptomics, metabolomics, and phenotypic datasets (Supplementary Figure 3). Hierarchical clustering of samples (rows) based on this integrated feature set cleanly separated the floxed and knockout mice groups into two major branches, with only minor sub-clustering within each group, demonstrating that the DIABLO-selected features collectively capture the biological distinction between genotypes. Knockout samples were characterized by elevated levels of the amino acid metabolism gene *Asns*, ceramides, the metabolic hormone *Fgf21*, and acylcarnitines, while flox samples showed relatively higher levels of triglycerides and glucose-related features. Critically, hierarchical clustering of the features themselves (columns) revealed that the top-ranked discriminatory variables were not confined to a single modality layer: transcriptomic (blue), metabolomic (green), and phenotypic (red) features were interspersed throughout the column dendrogram rather than segregating by data type. This intermixing indicates that no single data modality alone was responsible for the clear class separation; rather, the discrimination between flox and *Hmgcr* knockout liver samples emerged from coordinated, cross-omics signals, with gene expression, metabolite abundance, and phenotypic variables each contributing complementary and mutually reinforcing information. Notably, within the knockout branch, sample 49 displayed a comparatively muted expression and metabolite profile across the key discriminatory features, more closely resembling the flox pattern than its knockout counterparts, consistent with our earlier unsupervised MOFA-based observation that *Hmgcr* knockout was likely incomplete or ineffective in this individual. These results highlight the value of a supervised multi-omics integration approach for capturing a more complete and robust molecular signature of *Hmgcr* knockout than any individual data modality could provide on its own.

## Discussion

The central position of glucose in the DIABLO integrative multi-omics network in Figure 3 raises the possibility that impaired glucose homeostasis represents an important component of the metabolic response to *Hmgcr* knockout. Although the network does not establish causality, one plausible interpretation follows from the hepatic substrate preference described previously [5]: under physiological conditions the liver meets its own energy demands primarily through fatty-acid oxidation and stores glucose as glycogen rather than oxidizing it, and in the fasted state it exports glucose to supply extrahepatic tissues. When mitochondrial fatty-acid β-oxidation is disrupted, as occurs upon *Hmgcr* knockout, the liver shifts towards glucose utilization to cover its own energy requirements, reducing hepatic glucose output and contributing to systemic hypoglycaemia. Consistent with this interpretation, food intake was not significantly reduced in *Hmgcr*-knockout animals relative to floxed controls [5], indicating that the observed metabolic state does not arise from decreased nutrient intake. The resulting cellular energy deficit, in which hepatocytes are unable to meet their energy requirements despite preserved nutrient supply, would be expected to activate adaptive stress-response pathways, including those mediated by the hepatokine *Fgf21*.

*Fgf21* constitutes the network’s other central hub in Figure 3, connected directly to glucose and to multiple lipid metabolites. *Fgf21* is predominantly expressed in the liver [29] and functions as a hepatokine that is induced during fasting and nutrient deprivation [30, 31], as well as during mitochondrial dysfunction and other forms of metabolic stress [32]. It coordinates systemic adaptations to altered energy availability [30] and is regulated through hepatic stress-response pathways, including PPARα-dependent [31] and integrated stress-response signalling [32]. The negative association between *Fgf21* and glucose observed in the present network is consistent with previous reports that reduced glucose availability and hepatic energy deficiency induce *Fgf21* expression [31]. Because both hepatic fatty-acid oxidation and systemic glucose availability are reduced in *Hmgcr*-deficient mice, the present data cannot distinguish whether *Fgf21* induction reflects an intracellular energy deficit within hepatocytes or a response to systemic hypoglycaemia. Increased *Fgf21* expression may therefore represent an adaptive response to the combined effects of liver injury, impaired hepatic energy metabolism, and reduced glucose availability. Through its systemic actions on energy metabolism, *Fgf21* signalling may act to restore energy homeostasis under conditions in which hepatic metabolic capacity is compromised.

The accumulation of acylcarnitines provides further evidence of disturbed hepatic energy metabolism. HMGCR deficiency has previously been associated with severe hepatic dysfunction, impaired mitochondrial respiration, and disruption of mitochondrial fatty-acid β-oxidation [5]. Acylcarnitines are intermediates of the carnitine shuttle that facilitates the transport of long-chain fatty acids into mitochondria for β-oxidation, and their accumulation is commonly associated with incomplete fatty-acid oxidation [33]. The presence of octadecenoyl-carnitine (C18:1) in the integrative multi-omics network is therefore consistent with impaired mitochondrial lipid utilization [34, 35]. This interpretation points to a reduction in mitochondrial oxidative capacity, rather than an increase in fatty-acid supply, as the primary determinant of acylcarnitine accumulation. When oxidative capacity is compromised, long-chain fatty acids entering the mitochondria are incompletely oxidized, promoting the accumulation of partially oxidized lipid intermediates.

The concurrent identification of ceramides and hexosylceramides may suggest that the metabolic disturbance extends beyond the carnitine shuttle to sphingolipid metabolism. Ceramides are central components of sphingolipid metabolism and can accumulate during lipid overload and metabolic stress, including mitochondrial dysfunction [36] and endoplasmic reticulum stress, which has also been reported following HMGCR inhibition [37]. Their co-occurrence with acylcarnitines is consistent with impaired mitochondrial oxidative capacity as a common underlying cause. Under conditions of impaired mitochondrial oxidative capacity, fatty acids that cannot be fully oxidized may therefore contribute both to the accumulation of acylcarnitines through incomplete β-oxidation and to the accumulation of sphingolipid intermediates through alternative lipid metabolic pathways. Together, these metabolite classes provide complementary evidence of disturbed lipid utilization and hepatic metabolic stress.

The association of *Asns* and *Aldh1l2* with the glucose-centered network further supports the interpretation that *Hmgcr* deficiency triggers a coordinated transcriptional and metabolic response extending beyond the disruption of cholesterol biosynthesis. *Asns* encodes asparagine synthetase, which catalyses the synthesis of asparagine from aspartate and glutamine and links amino-acid metabolism to cellular nutrient availability and the integrated stress response [38]. *Aldh1l2* encodes mitochondrial aldehyde dehydrogenase 1 family member L2, an enzyme involved in mitochondrial folate metabolism and the oxidation of 10-formyltetrahydrofolate, thereby connecting one-carbon metabolism with mitochondrial redox homeostasis [39, 40]. The co-selection of these genes alongside glucose, *Fgf21*, and lipid-associated metabolites in the DIABLO model suggests that the metabolic consequences of *Hmgcr* deficiency extend across several interconnected pathways, encompassing glucose homeostasis, amino-acid metabolism, mitochondrial function, and lipid remodelling. In particular, the involvement of *Asns* is consistent with an adaptive response to altered nutrient availability or cellular stress, whereas *Aldh1l2* implicates mitochondrial one-carbon metabolism in the broader response. Considered together with the central position of glucose and the associations between *Fgf21* and lipid metabolites, these findings support a model in which severe hepatic metabolic disruption is accompanied by coordinated changes in energy metabolism, stress-responsive transcription, and lipid handling. However, because DIABLO identifies features that contribute to multivariate discrimination and captures associations among selected variables, these relationships should be interpreted as evidence of coordinated metabolic remodelling rather than proof of direct regulatory interactions or causal relationships between the genes and glucose metabolism.

Overall, the DIABLO integrative multi-omics network supports a model in which *Hmgcr* deficiency induces severe hepatic metabolic dysfunction and a shift in hepatic substrate utilization. Reduced glucose availability may represent an important component of this response and may be associated with activation of *Fgf21*-mediated stress signalling and impaired utilization of lipid-derived energy. At the same time, impaired mitochondrial lipid utilization may promote the accumulation of acylcarnitines, whereas broader disturbances in lipid homeostasis may contribute to the accumulation of ceramides and hexosylceramides. The integrative multi-omics network therefore provides a potential mechanistic framework linking glucose deficiency, *Fgf21*-mediated stress signalling, mitochondrial dysfunction, altered lipid metabolism, and hepatic injury. Importantly, the directionality of these relationships remains hypothetical, as the associations identified by DIABLO do not establish whether reduced glucose availability is a primary driver of the observed molecular changes or a downstream consequence of hepatic dysfunction.

The robustness of the biological interpretation suggested above rests on the strength of the underlying class separation achieved through multi-omics integration, which we would like to briefly highlight. In the unsupervised MOFA analysis, Latent Factor 1 captured substantial variance jointly across transcriptomic, metabolomic, and phenotypic layers (Supplementary Figure 1), indicating that a shared axis of biological variation, rather than noise unique to any single platform, was driving sample structure. Projecting the MOFA factors into non-linear t-SNE and UMAP embeddings further revealed a clean, near-complete separation of flox and knockout samples (Supplementary Figure 2), obtained entirely without supervision on class labels. This unsupervised concordance was subsequently reinforced by the supervised DIABLO analysis, in which hierarchical clustering of samples based on the top cross-omics discriminant features again cleanly resolved flox and knockout groups into two clearly separated branches (Supplementary Figure 3). The convergence of unsupervised and supervised approaches, using largely non-overlapping analytical strategies and objective functions, on the same underlying class structure provides strong evidence that this separation is not an artifact of overfitting or model-specific bias. Consequently, the features jointly selected by MOFA and DIABLO, spanning gene expression, metabolite abundance, and phenotypic measurements, are unlikely to reflect spurious or platform-specific correlations, and instead very likely represent a genuine, biologically coordinated molecular signature associated with *Hmgcr* knockout.

The robustness of the DIABLO-based integrative approach employed in this study is supported by several factors. First, the DIABLO model achieved 90% accuracy in classifying flox vs. knockout samples on the held-out subset in the present study. Second, the reliability of DIABLO is further supported by its established track record across a range of prior multi-omics applications. DIABLO has been successfully applied to identify robust, biologically coherent molecular signatures in diverse experimental and clinical settings, including the characterization of coordinated developmental trajectories across multiple omics layers during the first week of human life [41], demonstrating its capacity to extract reproducible, cross-platform biological signal even in cohorts of comparable or smaller size than the present study. More broadly, DIABLO has consistently been shown to identify features with strong biological relevance while achieving predictive performance comparable to established supervised methods [11]. Taken together, this body of prior work supports the reliability and biological validity of the DIABLO-selected features reported here, reinforcing confidence that the multi-omics signature identified in the present *Hmgcr* knockout model reflects genuine, coordinated molecular changes rather than method-specific artifacts.

A limitation of the present study is the relatively small sample size (n = 20 mice), which is inherent to the resource-intensive nature of generating matched transcriptomic, metabolomic, and phenotypic data within a controlled genetic mouse model. Homozygous HMGCR KO is lethal, and breeding sufficient numbers of heterozygous animals is difficult and highly time-consuming. Small sample sizes can generally limit statistical power, increase the risk of overfitting in multivariate models, and reduce the generalizability of findings to broader or more heterogeneous populations. However, several features of the present study help mitigate these concerns. First, the use of a genetically controlled knockout model, in which *Hmgcr* deletion was induced in adult animals on a uniform genetic background, minimizes confounding variability that is typically present in human or outbred cohort studies, allowing biological signal to be more readily distinguished from noise even with limited sample numbers. Second, the magnitude and consistency of the observed effect substantially reduce concerns about statistical fragility: the near-complete separation between flox and knockout groups was independently reproduced across unsupervised (MOFA) and supervised (DIABLO) integration frameworks, as well as across two distinct non-linear embedding methods (t-SNE and UMAP), each relying on different underlying assumptions and objective functions. Such consistent, large-effect-size separation across multiple analytical approaches strongly suggests that *Hmgcr* knockout exerts a profound and readily detectable effect on hepatic and systemic metabolism, rather than a subtle signal that would be more vulnerable to sample size limitations. A further consideration is that *Hmgcr* was deleted in all tissues rather than selectively in hepatocytes, so the hepatic molecular changes reported here may partly reflect systemic consequences of whole-body HMGCR loss in addition to cell-autonomous effects in the liver.

Nonetheless, future studies incorporating larger cohorts, independent validation datasets, sampling at multiple time points, and complementary functional experiments will be valuable for further validating and extending the biological interpretations proposed here, particularly regarding the direction of causality between glucose availability, *Fgf21* signalling, and hepatic lipid metabolism, and for confirming the proposed adaptive role of *Fgf21* signalling in the hepatic response to impaired fatty-acid oxidation.

## Conclusion

The DIABLO-derived multi-omics network identifies glucose as a central hub connecting hepatic *Fgf21*, *Asns*, *Aldh1l2*, acylcarnitines, ceramides, and hexosylceramides following *Hmgcr* knockout. The network is consistent with a model in which impaired mitochondrial fatty-acid oxidation shifts the liver towards glucose utilization, producing a state characterized by reduced glucose availability, activation of *Fgf21*-mediated stress signalling, and impaired utilization of lipid substrates. The accompanying accumulation of acylcarnitines and ceramides may reflect impaired mitochondrial lipid utilization and hepatic lipotoxic stress. Overall, these findings suggest that glucose deficiency and the resulting *Fgf21*-mediated stress signalling may represent an important component of the metabolic consequences of *Hmgcr* deficiency, linking hepatic energy deprivation to mitochondrial lipid dysfunction and liver injury. Together, these findings identify a coordinated hepatic *Fgf21*–glucose–lipid axis as a candidate mechanistic link between HMGCR inhibition and mitochondrial dysfunction, and provide a framework for future functional studies testing whether intervention at any node of this axis alters the metabolic consequences of HMGCR inhibition.

## Acknowledgments

KG, DR, MD, HBS, and NO are supported by European Regional Development Fund project “Functional Omics Analysis of Metabolic Diseases to Advance Drug Discovery Research Excellence in LIOS - TARGETWISE” (No.1.1.1.5./2/24/A/003). HBS is supported by the Swedish Research Council (Vetenskapsrådet 2022-00562).

## Code availability

The codes used for performing MOFA and DIABLO integrative multi-omics analyses are publicly available via R markdown notebooks and can be accessed at the following github repository https://github.com/NikolayOskolkov/HMGCR_Integration

## Data availability

The RNAseq data were deposited and are publicly available under GEO accession number GSE347213. Metabolomics abundance tables and meta-information were deposited at Zenodo at https://zenodo.org/records/11203607, and doi-address https://doi.org/10.5281/zenodo.11203607.

## Supplementary Figures

**Supplementary Figure 1.**
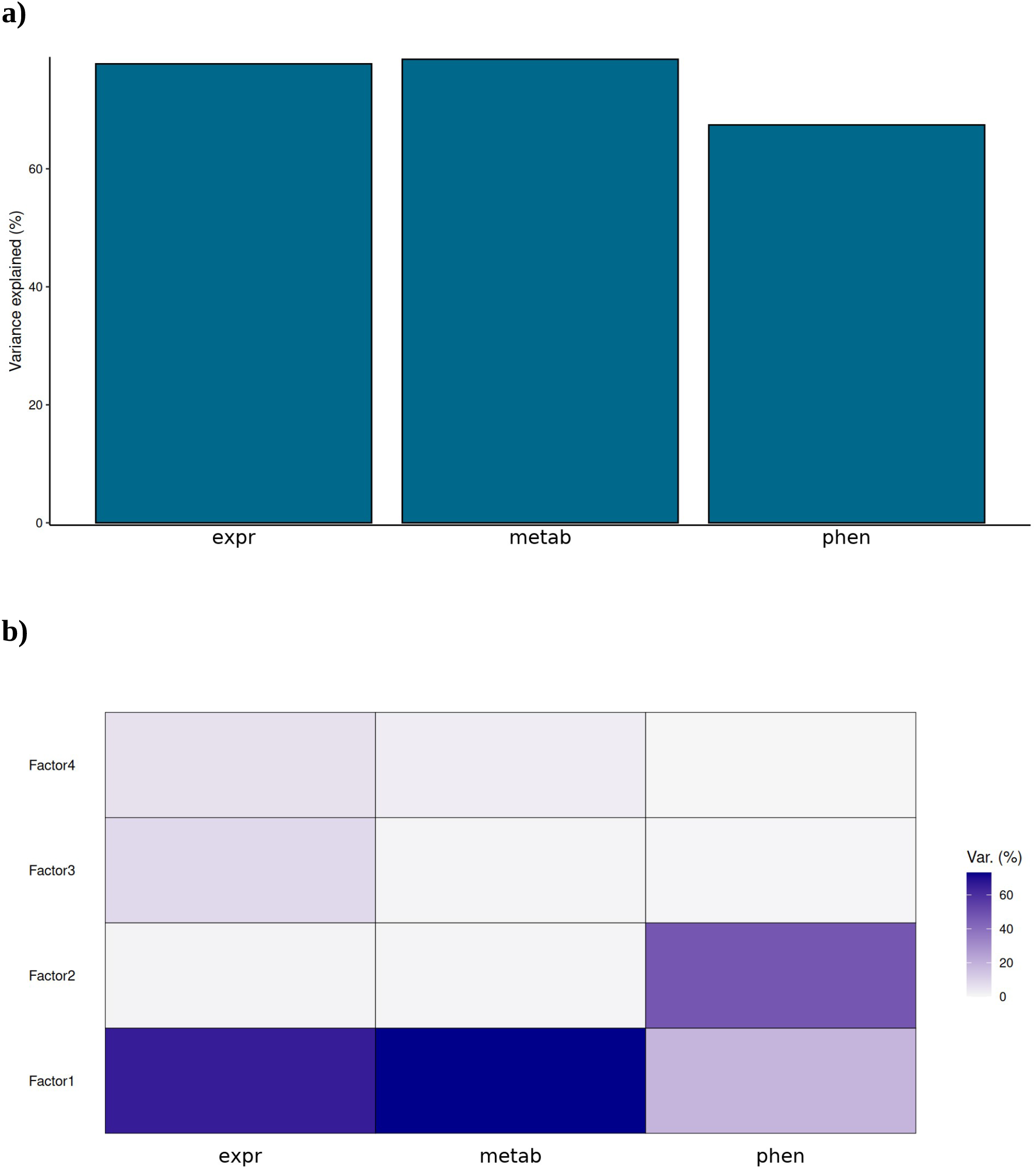
Outcome of MOFA integration of liver transcriptomics (expr), metabolomics (metab) and phenotypic (phen) data of the *Hmgcr* knockout and control (flox) mice: a) contribution of explained variance by each omic, b) contribution of variance explained by each modality to the MOFA latent factors.

**Supplementary Figure 2.**
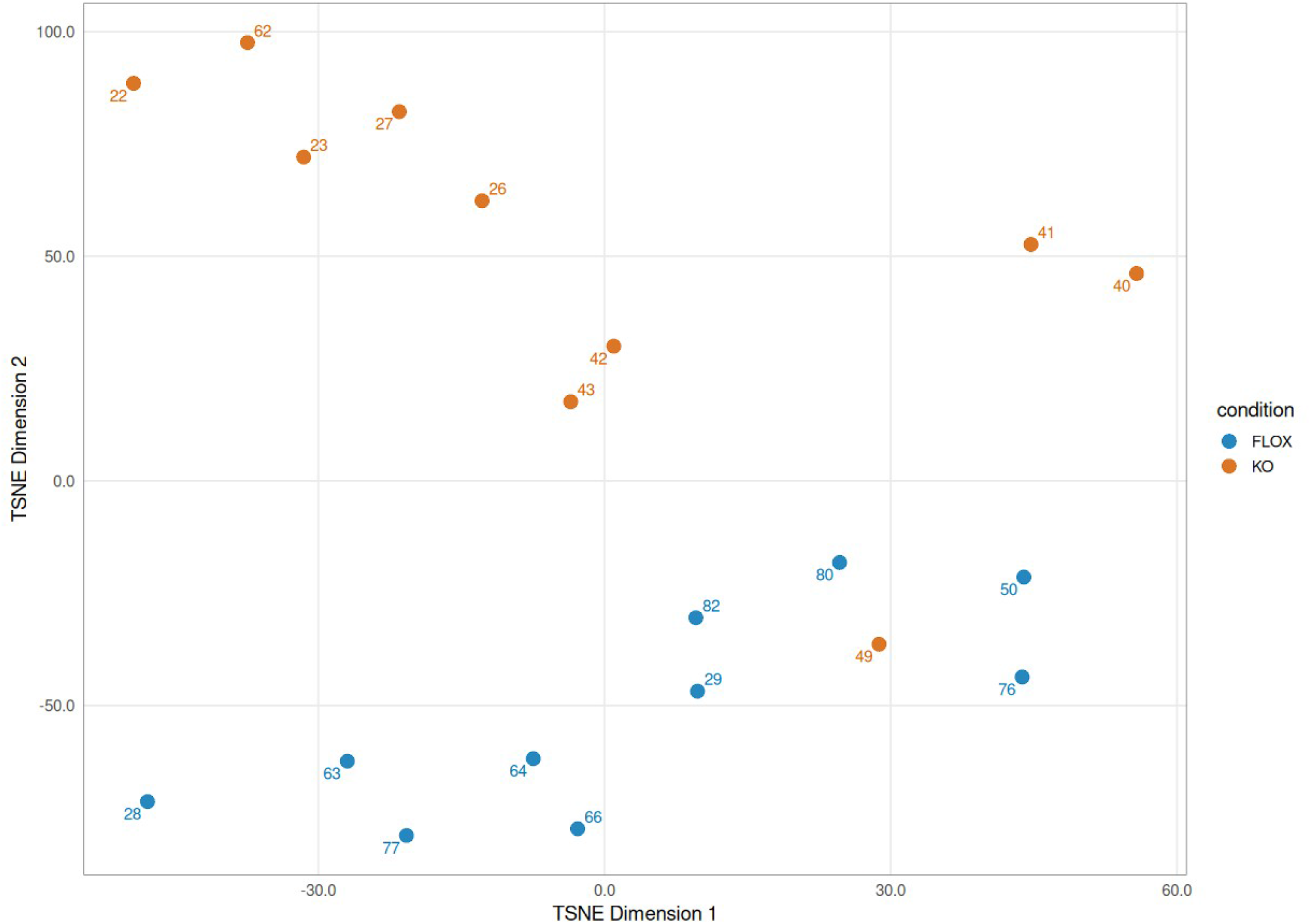
t-SNE dimensionality reduction computed on MOFA Latent Factors (LFs) as a result of multi-omics integration of liver transcriptomics, metabolomics and phenotypic data of the *Hmgcr* knockout and control (flox) mice.

**Supplementary Figure 3.**
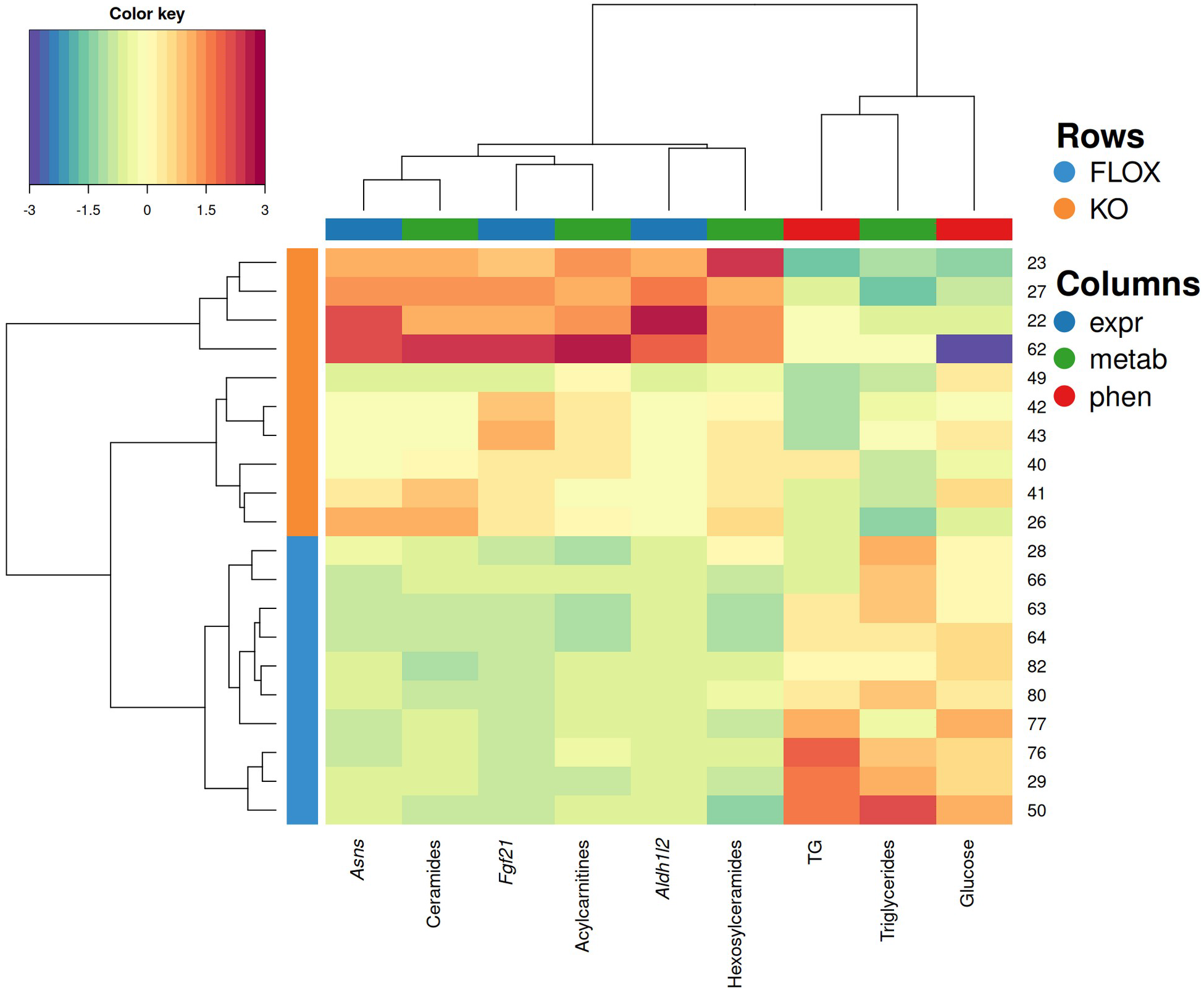
Integrative multi-omics heatmap shows clear separation of the *Hmgcr* knockout (KO) and control (flox) groups and demonstrates linkage between cross-omics features resulted from DIABLO integration of liver transcriptomic (blue), metabolomic (green), and phenotypic (red) features. Notations in the heatmap: TG denotes triglycerides measured by biochemical assays; in contrast, Triglycerides denote the metabolite Triacylglyceride (16:0_33:1) TG(16:0_33:1) measured in the metabolomics mass spectrometry experiment; Acylcarnitines, Ceramides and Hexosylceramides denote Octadecenoyl-carnitine C18:1, Ceramide (d18:2/18:0) Cer(d18:2/18:0), and Hexosylceramide (d18:2/24:0) HexCer(d18:2/24:0), respectively.

